# Fewer but more effective spikes during a cortical rhythm in primates

**DOI:** 10.64898/2026.12.09.772377

**Authors:** Patrick Jendritza, John Reynolds

## Abstract

How does cortical network state influence communication between neurons? Here we address this question using Neuropixels recordings from more than 10,000 neurons in the posterior parietal cortex of awake marmosets. We identify a prominent ∼10 Hz rhythm that is present in both spiking activity and local field potentials and show that its amplitude predicts reaction times, linking it to spontaneous fluctuations in behavioral state. By exploiting simultaneous recordings of hundreds of neurons, we identify putatively monosynaptically connected pairs and quantify the efficacy of each connection as the probability that a presynaptic spike elicits a postsynaptic spike. During strong ∼10 Hz activity, transmission efficacy is higher even though overall firing rates are lower. Within each oscillatory cycle, efficacy varies approximately two-fold and lags population firing rate by ∼14 ms, producing a hysteresis loop. This modulation is not accounted for by instantaneous presynaptic or postsynaptic rates. These findings suggest that strong ∼10 Hz activity marks a cortical state of fewer but more effective spikes. Because spiking is energetically costly, such a state could support communication at reduced metabolic cost.

## Introduction

The brain must dynamically regulate neuronal communication to adapt to changing behavioral demands. At the level of individual neurons, this involves regulating both the generation of spikes and their influence on other neurons. Previous work has shown that this influence can vary with brain state and attention, allowing the same anatomical connections to support different levels of effective transmission (English et al. 2017; Hembrook-Short et al. 2019). However, how ongoing population dynamics shape the relationship between neuronal firing and effective spike transmission remains poorly understood. Cortical oscillations in the ∼10 Hz (“alpha”) range provide a particularly prominent example of such population dynamics.

Alpha rhythms are among the most robust rhythms in the human brain (Berger 1929) and are found across mammalian species and cortical areas (Hoffman et al. 2024; Fransen et al. 2016; Chatila et al. 1992; Huang et al. 2021; Johnston et al. 2019). Their magnitude varies with behavioral state and attention, and elevated alpha is often associated with reduced cortical excitability and rhythmic inhibition (Huang et al. 2021; Klimesch 2012; Jensen and Mazaheri 2010). Despite their ubiquitous presence, the functional role of these oscillations remains elusive. In particular, it is unclear what advantage rhythmic inhibition offers over continuous inhibition and how these oscillations influence synaptic communication between individual neurons. One challenge in addressing these questions is that it requires methods capable of probing spike transmission between neurons in vivo while behavioral state changes occur.

Here, we use large-scale extracellular recordings from more than 10,000 neurons in the marmoset posterior parietal cortex to quantify transmission efficacy, defined as the probability of spike transmission between putatively connected neurons. We show that spontaneous fluctuations in alpha amplitude predicted reaction times, indicating shifts in behavioral state. Strikingly, efficacy was higher during periods of strong alpha oscillations, despite markedly reduced firing rates. To resolve this apparent paradox, we performed phase-resolved analyses and found that efficacy was strongly modulated by alpha phase. Its peak did not coincide with the firing-rate peak but instead lagged it by ∼14 ms. This finding argues against simple postsynaptic depolarization mechanisms and instead suggests a delayed, activity-dependent enhancement of spike transmission within each alpha cycle, even as overall firing is reduced.

## Results

To determine how neuronal firing and spike transmission change with ongoing population dynamics, we recorded neuronal activity with Neuropixels probes in awake, behaving marmosets. We implanted custom recording chambers over the posterior parietal cortex (PPC), where alpha oscillations are prominent (Johnston et al. 2019; Hoffman et al. 2024). Chamber and recording locations were planned and validated by individually fitting marmoset 3D brain template models to the individual animals’ skull, extracted from CT scans (Fig. 1A top). The smooth cortical surface of the marmoset allowed repeated recordings across several areas of PPC with up to two Neuropixels probes simultaneously (Fig. 1a bottom). Recording sessions typically yielded hundreds of single units simultaneously per probe (Fig 1b). In total, we recorded 10,122 neurons across 58 penetrations in two animals across the PPC (Fig. 1b, c).

**Figure 1.**
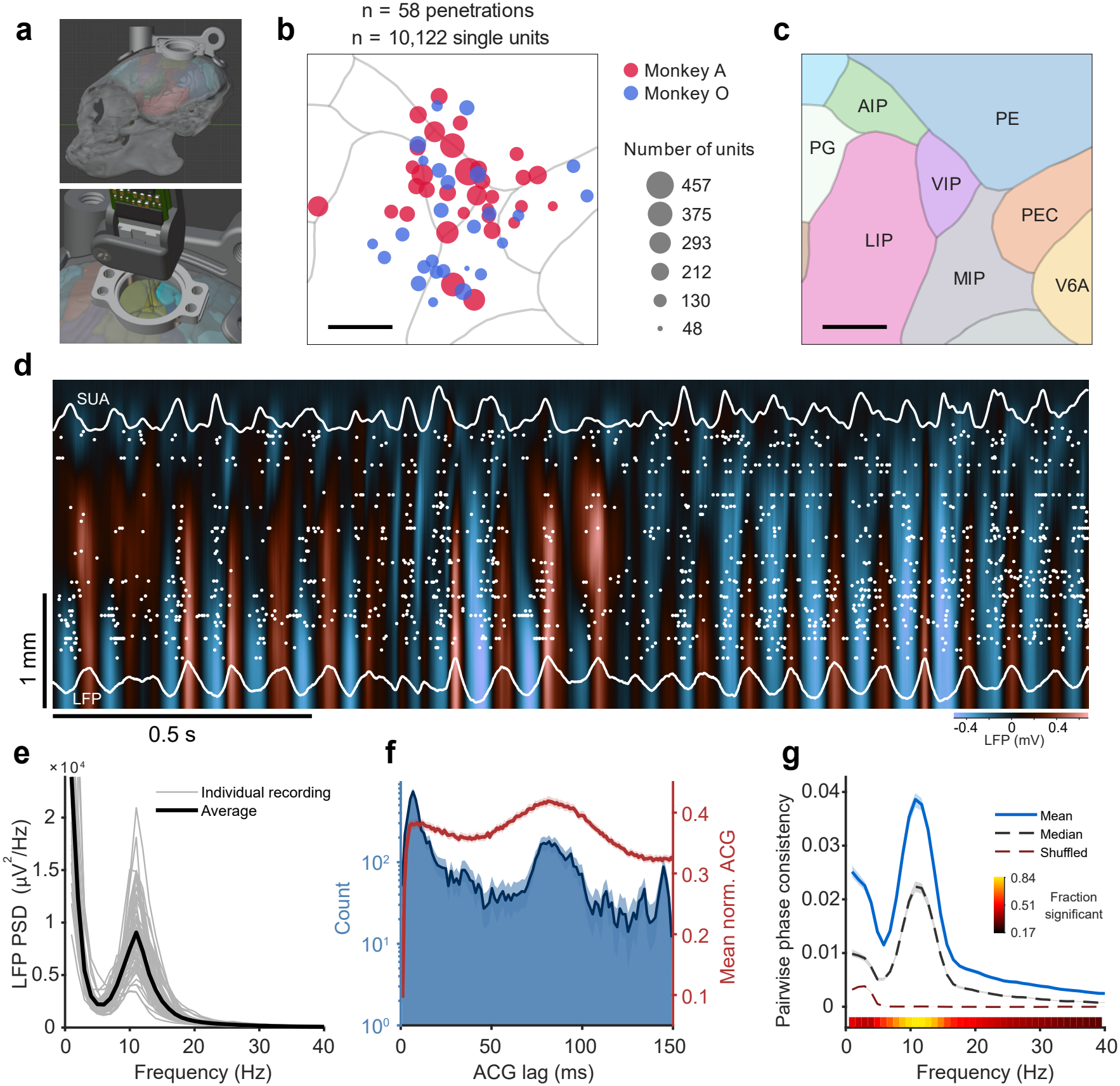
| Prominent ∼10 Hz oscillations in the spiking activity and LFP of the marmoset posterior parietal cortex. **a)** Recording preparation. Top, marmoset skull with an individually customized head post and recording chamber positioned over posterior parietal cortex. Colored regions inside the skull indicate template-based cortical areas used to guide chamber placement. Bottom, close-up of the Neuropixels recording approach, with two probes mounted in a custom holder and lowered through a silicone membrane into cortex during head-fixed recordings. **b)** Locations of all penetrations (n = 58) across recording sessions and animals. Circle size indicates the number of simultaneously recorded single units. 10,122 single units were recorded in total. Scale bar 1 mm. **c)** Cortical areas sampled across recordings based on template brain map, as outlined in B). **d)** Example recording segment showing alpha-rhythmic activity in spiking and local field potential (LFP). Colors indicate LFP amplitude; white dots indicate spike times from simultaneously recorded single units. Top white trace shows the smoothed population firing rate; bottom white trace shows the LFP averaged across channels. **e)** LFP power spectral density for individual electrode penetrations and average. **f)** Mean normalized autocorrelogram (ACG) and single-unit peak-lag histogram (shading, pointwise 99% bootstrap intervals). Fourier analysis using lags up to 500 ms yielded a peak at 11.23 Hz. **g)** Population spike–LFP phase locking quantified by pairwise phase consistency. Mean (blue) and median (dashed black) pairwise phase consistency are shown for significantly phase-locked neurons; red dashed line indicates the spike-time shuffled control. Shading indicates 99% bootstrap confidence intervals. The color strip shows the fraction of neurons significantly phase-locked at each frequency.

### Alpha rhythms in LFPs and spiking

Spontaneous alpha oscillations were prominent in local field potentials (LFPs) and were reflected in the timing of single-unit spikes, even during free viewing of a uniform gray screen (Fig. 1d). The LFP power spectrum showed a pronounced peak at ∼11 Hz (Fig. 1e, 10.78 ± 0.68 Hz across penetrations, mean ± SD, range 7–12 Hz), which exceeded the fitted aperiodic background in all 58 penetrations (median excess 9.48 dB, range 5.09–12.68 dB). The observed rhythm was also present in the temporal structure of spiking. The mean spike autocorrelogram and the single-unit peak-lag histogram both showed a peak around 82 ms (Fig. 1f, 82.0 and 81.8 ms, with 95% bootstrap intervals of 79.0–85.0 and 78.8–84.8 ms, respectively). To estimate the rhythm’s frequency across several cycles, we applied Fourier analysis to the mean autocorrelogram out to 500-ms lags and found a peak at 11.23 Hz (95% bootstrap interval, 11.11–11.29 Hz), close to the LFP alpha peak. To quantify spike–field coupling, we computed pairwise phase consistency between single-unit spikes and the LFP across frequencies (Fig. 1g). The mean spectrum peaked at 11.03 Hz (95% bootstrap interval, 10.82–11.28 Hz), and the median spectrum peaked at 11.18 Hz (10.98–11.43 Hz). Of the 9,446 eligible units, 6,870 (72.7%) showed significant spike–LFP phase locking in at least two adjacent frequency bins within 7–15 Hz, indicating robust phase-locking of spiking activity to the ongoing alpha LFP rhythm.

### Stronger alpha, slower reaction times

We next asked whether the observed alpha rhythm was behaviorally relevant. Animals therefore performed a visual detection task in which they detected a small peripheral target in the presence of high-contrast distractors (Fig. 2a). This task allowed us to test whether trial-to-trial fluctuations in alpha amplitude before target onset predicted reaction time. On each trial, a small Gaussian target appeared at a variable delay (median: 0.76 s; range: 0.69–2.26 s) on a uniform gray background, either 2.5° to the left or right of a fixed central location. To obtain a reward, animals had to maintain fixation on the target for 600–900 ms. Task difficulty was increased by continuously flashing high-contrast black bars, beginning at target onset, with each bar spanning the full monitor and appearing for 125 ms followed by a 25 ms blank interval. Figure 2b depicts an example trial, including eye position, visual stimulation, reward timing.

**Figure 2.**
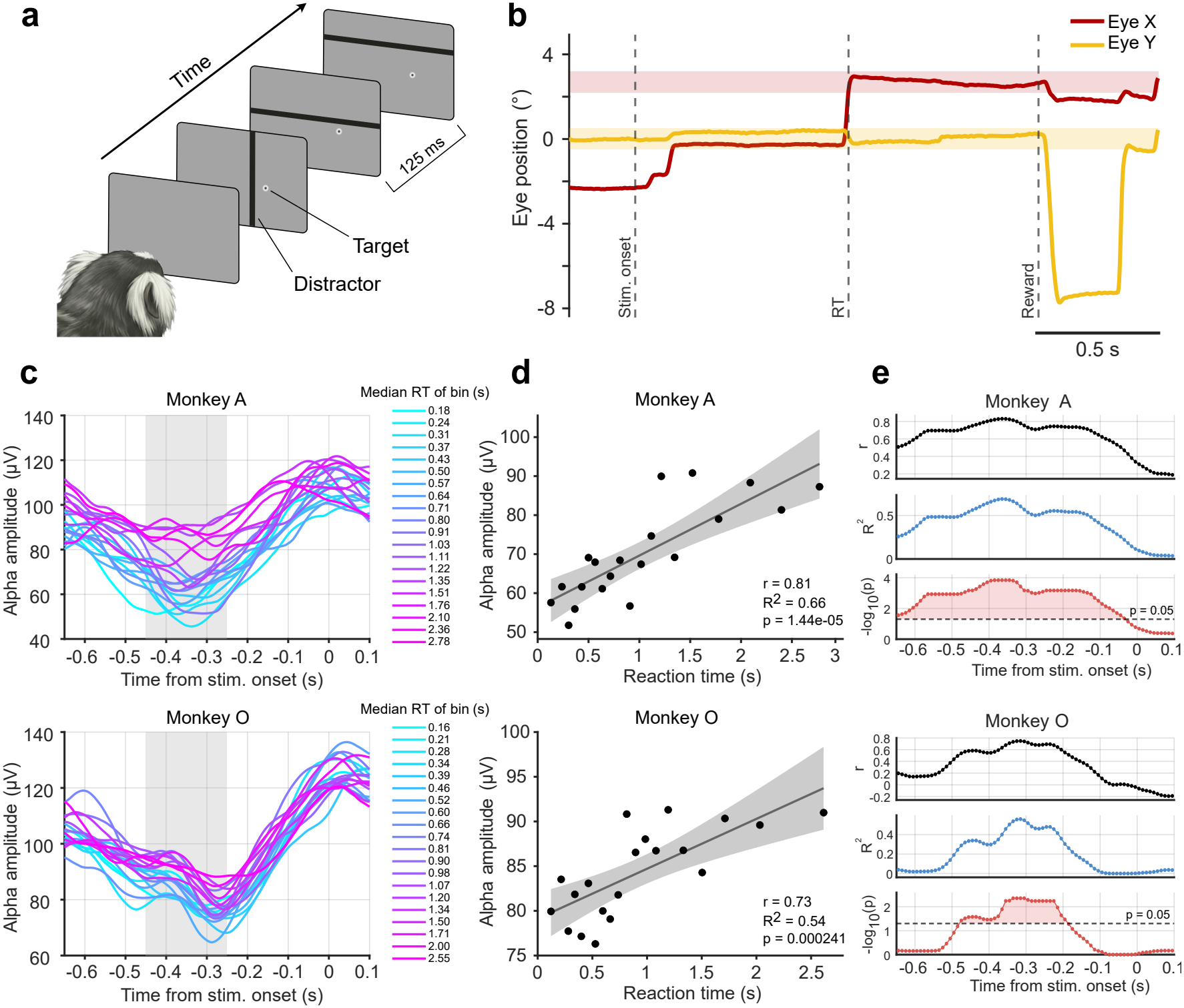
| Pre-stimulus alpha amplitude predicts reaction time. **a)** Schematic of the visual detection task. After a variable delay on a uniform grey screen, a small target appeared to the left or right of a fixed central location. The animal earned a reward by fixating the target for 600–900 ms. To increase task difficulty, high-contrast black bars were continuously flashed at random locations, beginning at target onset (125 ms on, 25 ms blank). **b)** Example trial. Red and yellow traces show horizontal and vertical eye position, respectively. Dashed lines mark target onset, the first fixation of the target, used as reaction time, and reward delivery after sustained target fixation. Shaded regions indicate the horizontal and vertical target fixation windows. **c)** Alpha amplitude aligned to target onset for trials grouped by reaction-time percentile. Each colored trace represents one reaction-time bin. Slower reaction times were associated with higher alpha amplitude preceding target onset. Grey area indicates analysis window for correlation in d. In c–e, Monkey A is shown above Monkey O. **d)** Correlation between reaction time and prestimulus alpha amplitude calculated across reaction-time bins. Each point represents one bin; the grey line indicates the linear regression with confidence interval. **e)** Time-resolved correlation between alpha amplitude and reaction time across 20 reaction-time percentile bins in consecutive 10-ms windows. The correlation coefficient (top), coefficient of determination (middle), and −log₁₀ of the FDR-adjusted p values (bottom) are shown as a function of time, revealing a significant positive correlation preceding target onset.

To analyze the relationship between spontaneous fluctuation in behavioral state and alpha amplitude, we measured the reaction time (RT) in this task, defined as the time from target onset to the first correct fixation of the target. We then correlated the RT values with the pre-stimulus alpha amplitude. Given that high oscillatory power in the alpha range is associated with task disengagement and low attention (Bollimunta et al. 2008; Mathewson et al. 2009), we expected a positive correlation between the reaction time of the animal and the alpha amplitude prior to the onset of the stimulus. We pooled probe–trial observations across sessions for each animal individually (RT ≤ 3 s, yielding 2,008 observations from 12 sessions in Monkey A and 6,694 from 17 sessions in Monkey O) and binned them based on how fast the animal detected the stimulus during a given trial (20 bins by percentile). We then calculated the average time course of the alpha amplitude around the time of target onset for each RT bin (Fig. 2c) and observed that alpha amplitude was consistently lower for fast-RT trials than for slow-RT trials during the pre-stimulus period (Fig. 2c). To quantify this relationship, we averaged alpha amplitude from −0.45 to −0.25 s relative to stimulus onset and correlated it with reaction time across RT bins. This revealed a positive correlation in both animals (Monkey A: r = 0.81, R^2^ = 0.66, p = 1.4×10^−5^; Monkey O: r = 0.73, R^2^ = 0.54, p = 2.4×10^−4^; Fig. 2d). To determine the temporal evolution of this relationship, we recomputed the correlation across the same 20 reaction-time percentile bins in consecutive 10-ms windows aligned to target onset. This analysis revealed that the correlation between alpha amplitude and reaction time was strongest 0.3–0.4 s before stimulus onset (Fig. 2e). Because the task permitted very long reaction times, for which a relationship with prestimulus alpha amplitude was not expected, we restricted the analysis to trials with RTs ≤ 3 s to avoid diluting the relationship observed at shorter reaction times. To ensure that the result did not depend on this necessarily arbitrary threshold, we repeated the analysis across a range of maximum RT cutoffs and found that the relationship was highly robust (Supplementary Figure 1). Together, these results show that spontaneous fluctuations in prestimulus alpha amplitude predict the speed of subsequent target detection under challenging distractor conditions.

### Higher efficacy but lower firing rate

We next asked how fluctuations in alpha amplitude relate to neuronal activity at the level of single neurons and their interactions. We first analyzed alpha power across the entire recording duration and defined periods of high and low alpha amplitude using amplitudes above the 70th percentile and below the 30th percentile, respectively, after detrending for slow fluctuations (Fig. 3a). Consistent with the suppressive nature of alpha in previous reports (Haegens et al. 2011; Chapeton et al. 2019), neuronal firing rates were significantly reduced during periods of high alpha amplitude (Fig. 3b–d; mean: 6.89 versus 8.93 spikes/s during low-alpha periods; 22.9% reduction; p ≤ 0.0001, clustered sign-flip permutation test). This effect was highly consistent across individual recording penetrations and animals (Supplementary Figure 2) and was observed both for well-isolated single units (n = 10,122) and for additional units that did not meet strict single-unit criteria (n = 21,926 units in total; see Methods).

**Figure 3.**
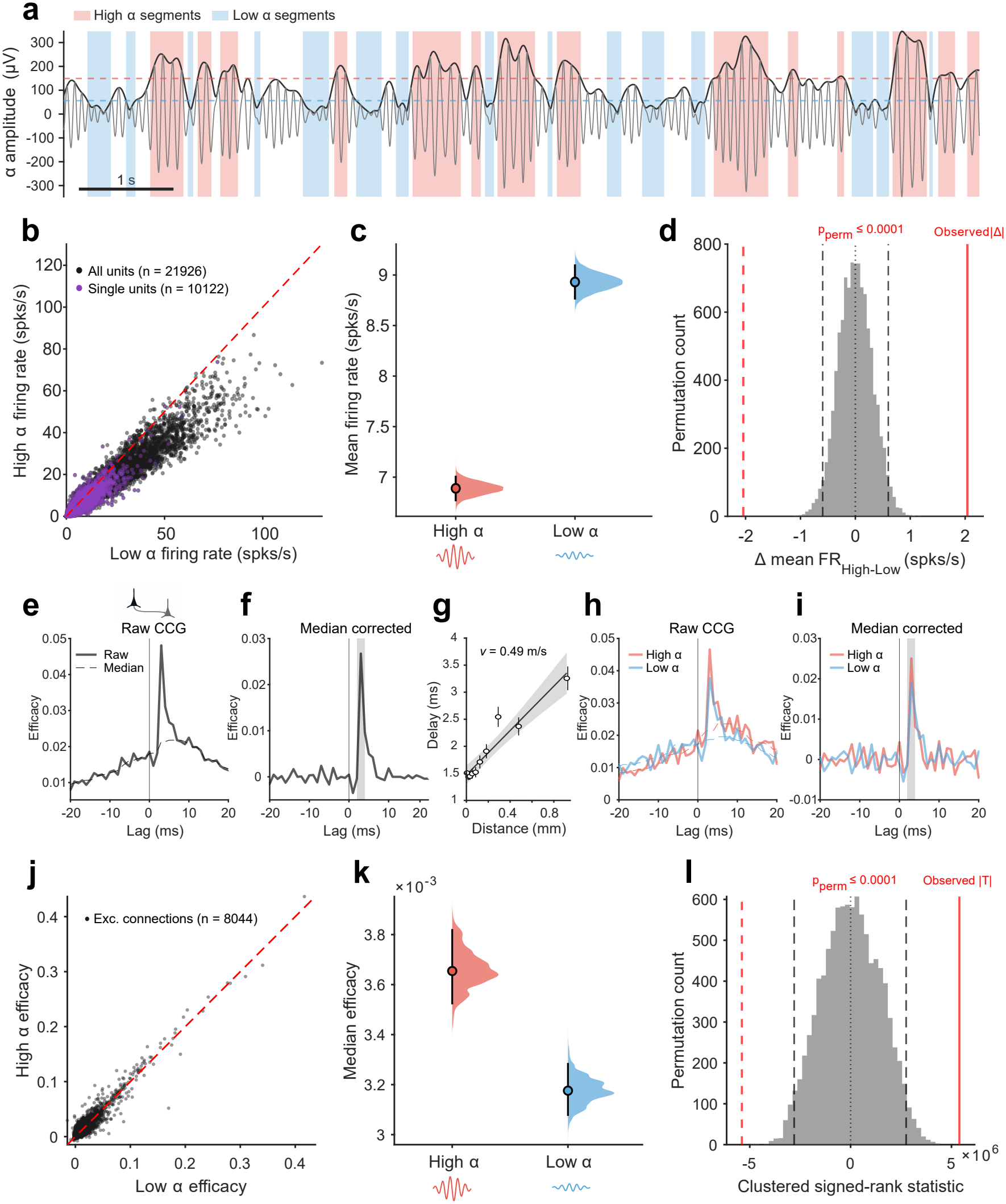
| High alpha epochs show lower firing rates but higher efficacy. **a)** Filtered alpha-band LFP and Hilbert envelope. Shading marks amplitudes above the 70th percentile (red) or below the 30th percentile (blue). **b)** Comparison of firing rates during high- and low-alpha periods (21,926 units, including 10,122 single units in purple). Most units fall below unity (dashed red line). **c)** Mean firing rates and their bootstrap distributions by alpha state. **d)** Permutation distribution of the mean firing-rate difference (10,000 clustered sign flips, two-sided p ≤ 0.0001). **e)** Raw cross-correlogram and sliding-median baseline for a putatively monosynaptically connected neuron pair. **f)** Median-corrected cross-correlogram for the same pair, revealing a sharp peak near 3 ms. **g)** CCG peak delay versus estimated inter-neuron distance (10 bins). Error bars show 95% CIs for bin means. Grey shading marks the fit’s pointwise 95% confidence band. The inverse slope gives the estimated propagation velocity *v*. **h, i)** High- and low-alpha cross-correlograms before and after median correction. **j)** Comparison of efficacy during high- and low-alpha periods for all 8,044 putatively excitatory connections. Each point represents one connection. The dashed red line indicates unity. **k)** Median efficacy during high- and low-alpha periods. Shading shows connection-level bootstrap distributions. Circles indicate observed medians and error bars show 95% bootstrap CIs. **l)** Signed-rank permutation distribution for the efficacy difference (10,000 clustered permutations, two-sided p ≤ 0.0001). In d and l, red lines mark the observed statistic and its reflection, black dashed lines delimit the central 95% of the null distribution, and dotted lines mark zero.

The large number of simultaneously recorded neurons enabled us to probe functional interactions between single neurons. We performed cross-correlation analyses between pairs of single neurons recorded on each probe to identify putatively connected pairs (Fig. 3e). Sharp, short-latency peaks in spike cross-correlograms are widely used to infer monosynaptic connections (Barthó et al. 2004; Fujisawa et al. 2008; Takeuchi et al. 2011), and the approach has been validated for pyramidal-to-interneuron connections in mouse CA1 by evoking presynaptic spikes (English et al. 2017). Yet shared input and indirect pathways can also produce correlations resembling those of directly connected pairs (Stevenson et al. 2008; Das and Fiete 2020; English et al. 2017). To reduce the influence of shared rate fluctuations, we used a conservative procedure, subtracting a 10 ms sliding-window median from the raw cross-correlograms to remove offsets and slow correlation structure (Fig. 3f; see Methods). Furthermore, we excluded peaks near zero lag, which could reflect near-synchronous spiking driven by shared input. Specifically, we classified pairs as putatively monosynaptically connected only if their cross-correlogram exhibited a positive peak between 1 ms and 15 ms and the value at that lag exceeded seven baseline standard deviations in both the median-corrected and convolution-corrected cross-correlograms. For each corrected correlogram, we estimated the noise floor from lags 50–100 ms on either side of zero (Trepka et al. 2022). Of the 2,085,798 directed unit pairs screened, 8,044 (0.39%) were included in the efficacy analysis as putatively excitatory connections (6,162 in Monkey A and 1,882 in Monkey O). To test whether the sharp CCG peaks had delays consistent with synaptic transmission and axonal propagation, we asked whether peak delays increased with the distance between neurons, as expected from the time required for spikes to propagate along axons. We plotted CCG peak delays as a function of the distance between neuron pairs, as detected from the recording electrodes (Fig. 3g). Peak delays increased with distance, and the inverse slope yielded an estimated propagation velocity (*v*) of 0.49 m/s (95% bootstrap CI, 0.42–0.59 m/s, bootstrap p ≤ 0.0002), consistent with propagation velocities reported for local cortical connections (Gerard-Mercier et al. 2016; Murakoshi et al. 1993; Girard et al. 2001).

For each putatively connected pair, we then recomputed cross-correlograms separately for spikes occurring during high- and low-alpha periods (Fig. 3h), again applying the median-based correction (Fig. 3i). We use transmission efficacy to refer to the excess probability of a postsynaptic spike shortly after a presynaptic spike, as estimated from the corrected cross-correlogram. Efficacy per condition was quantified as the mean of the median-corrected cross-correlogram values within ±1 ms around the monosynaptic peak identified previously from the full session data. Transmission efficacy showed a robust modulation opposite to that of firing rate: transmission probability was significantly higher during periods of high alpha amplitude (Fig. 3 j-l; 0.003654 versus 0.003176 during low-alpha periods; 15.07% increase in the population median; p ≤ 0.0001, clustered signed-rank permutation test). To rule out the influence of number of spikes in the cross-correlation analysis, we also recalculated the efficacy when the number of presynaptic spikes was matched between the low and high alpha conditions (Supplementary Figure 3a-c; 0.003653 versus 0.003225; 13.24% increase; n = 8,044 connections; p ≤ 0.0001), as well as an additional control on the data that exclusively used the spontaneous data, without visual stimulation (Supplementary Figure 3d-f; 0.003129 versus 0.002814; 11.18% increase; n = 7,118 connections; p = 0.0003). This confirmed that the observed increase in efficacy persisted after matching presynaptic spike counts and was also present during spontaneous activity.

Thus, although high alpha states are characterized by reduced firing rates and lower apparent excitability, effective spike transmission between neurons is paradoxically enhanced during these periods. This dissociation between firing rate and efficacy suggests that alpha oscillations are not purely suppressive but are also linked to changes in neuronal communication.

### Phase-resolved spike transmission

To resolve this apparent paradox, we examined how efficacy varies across the phase of the alpha cycle. We therefore computed firing rates and efficacy as a function of the ongoing oscillatory phase, binning spikes into 12 phase bins during periods of high alpha power (≥70^th^ percentile of alpha amplitude) (Fig. 4a). For each phase bin, firing was calculated as described earlier, and efficacy was estimated by averaging the median-corrected cross-correlogram around the peak identified from the full-session data (see Methods). The phase-resolved efficacy analysis included 7,307 putatively excitatory connections from 58 penetrations.

**Figure 4.**
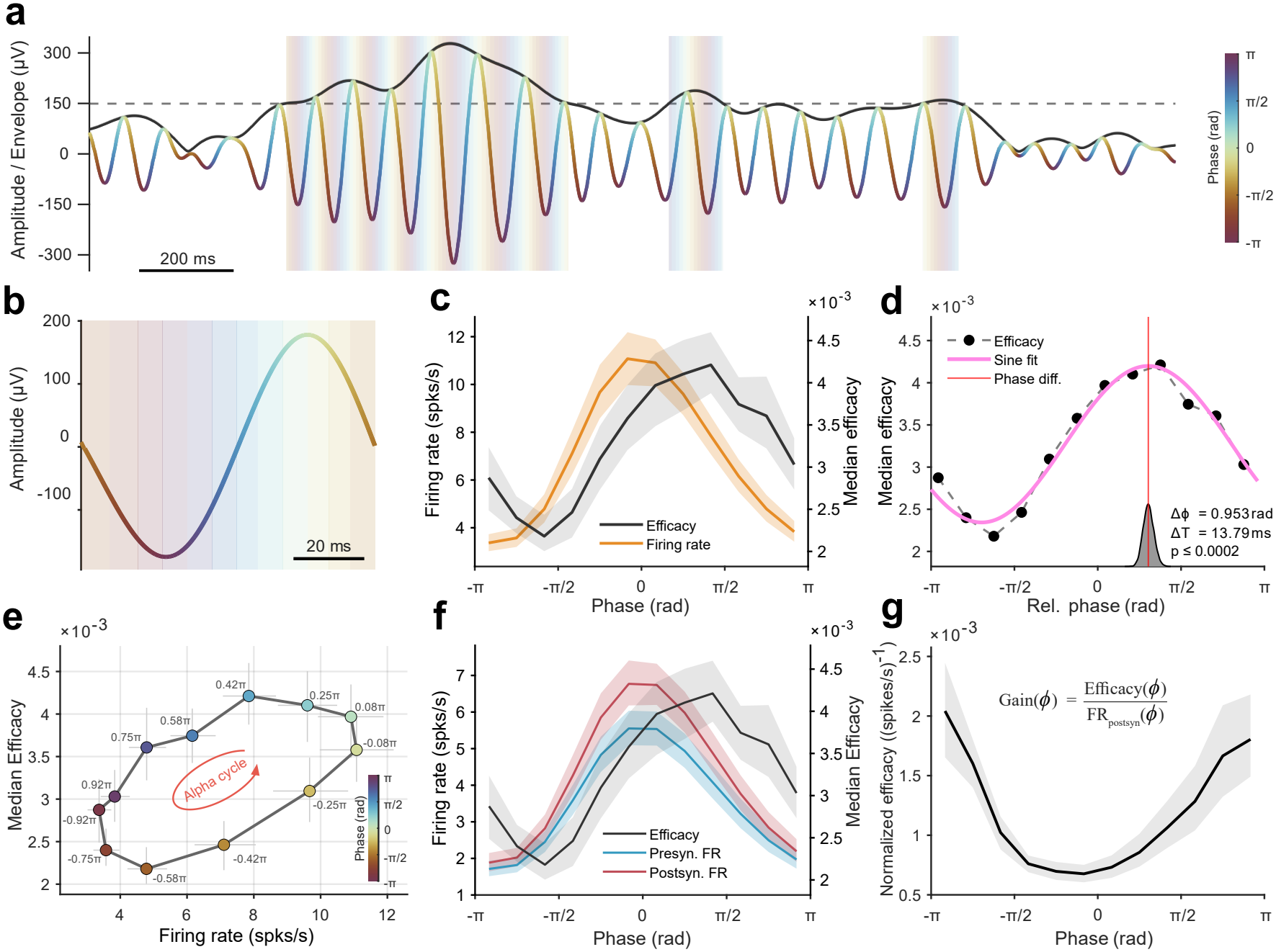
| Phase-dependent modulation of firing rate and efficacy across the alpha cycle. **a)** Example alpha-band LFP segment illustrating the phase-resolved analysis. The black trace shows the alpha envelope, the colored trace shows the band-pass-filtered LFP colored by instantaneous phase, and background shading indicates the 12 phase bins during high-alpha periods. The dashed line marks the 70th-percentile amplitude threshold used to select high-alpha epochs. **b)** Magnified view of a single alpha cycle illustrating the division of the oscillation into 12 equally spaced phase bins. Colors denote instantaneous alpha phase; scale bar, 20 ms. **c)** Phase-resolved population firing rate and efficacy across the alpha cycle. Shaded regions indicate 95% bootstrap confidence intervals (21,926 units, 7,307 connection pairs). **d)** Temporal offset between firing rate and efficacy. Phase is expressed relative to the firing-rate maximum. Points show median efficacy across phase bins and the magenta curve indicates a sinusoidal fit. Efficacy peaked after the firing-rate maximum (Δφ = 0.953 rad, ΔT = 13.79 ms at 11 Hz, red line). The gray density shows the penetration-bootstrap distribution of the phase difference (95% CI 0.767–1.159 rad). **e)** Hysteresis relationship between population firing rate and efficacy across the alpha cycle. Points correspond to phase bins and colors indicate alpha phase. Similar firing rates on the rising and falling portions of the cycle are associated with different efficacies, producing a loop trajectory. **f)** Phase-resolved firing rates of presynaptic (source) and postsynaptic (target) neurons together with efficacy for putatively excitatory connections. Shading indicates 95% bootstrap confidence intervals (3,543 presynaptic and 3,331 postsynaptic units). **g)** Phase-dependent gain, calculated as efficacy normalized by postsynaptic firing rate. Shading indicates the 95% bootstrap confidence interval.

As expected from strong phase locking observed earlier (Fig.1g) and previous reports, spiking was strongly modulated by alpha phase (Fig. 4c; cosine amplitude = 3.87 spikes/s, p ≤ 0.0001, permutation test). Transmission efficacy was also robustly modulated by alpha phase (Fig. 4c; cosine amplitude = 0.0009275, p ≤ 0.0001; circular correlation, ρ = 0.9828, p ≤ 0.0001), with the median nearly doubling from 2.18 × 10⁻³ at the trough to 4.21 × 10⁻³ at the peak. Surprisingly, efficacy did not follow the firing rate dynamics, instead the peak of the efficacy lagged the peak of the firing rate by approximately one-seventh of an alpha cycle, or 14 ms (Fig. 4d; ΔT = 13.79 ms, Δ*ϕ* = 0.953 rad, 95% CI = 0.767–1.159 rad, p ≤ 0.0002, bootstrap test). This phase shift suggested that instantaneous population firing rate alone could not account for spike transmission efficacy.

To examine this relationship directly, we plotted efficacy as a function of population firing rate across the alpha cycle (Fig. 4e). If spike transmission were determined solely by instantaneous firing rate, the relationship would follow a single curve. Instead, the trajectory forms a hysteresis loop: identical firing rates can occur at two distinct phases of the oscillatory cycle but are associated with markedly different efficacies. Specifically, efficacy is substantially higher after the firing-rate peak than before it. This loop structure reflects the delayed modulation of spike transmission relative to firing rate and illustrates the phase-dependent enhancement of efficacy during the alpha cycle.

Since efficacy is expressed in terms of the excess probability of a postsynaptic neuron firing given that a presynaptic neuron fired, it is intrinsically normalized by the number of presynaptic spikes. However, efficacy might also depend on the excitability state of the postsynaptic neuron. In other words, if the postsynaptic neuron is more excitable, as reflected by a higher instantaneous firing rate, the probability that incoming synaptic input contributes to a postsynaptic spike may also be increased. We therefore computed the strength of the neuronal connection normalized by the postsynaptic firing rate. This can be interpreted as a gain quantity that reflects how much the efficacy depends on the instantaneous postsynaptic firing rate. Figure 4f shows the phase-resolved firing rates of 3,543 presynaptic and 3,331 postsynaptic units. Under a simple proportional relationship in which efficacy is determined by instantaneous postsynaptic firing rate, this normalization should remove the phase-dependent modulation and yield an approximately flat gain curve across the alpha cycle. However, the gain was clearly modulated across the cycle (Fig. 4g; cosine amplitude = 6.251 × 10⁻⁴ (spikes/s)⁻¹, p ≤ 0.0001, permutation test; circular correlation, *ρ* = 0.9560, p ≤ 0.0001, permutation test). This analysis thus revealed that neither the presynaptic, nor the postsynaptic firing rate could explain the modulation of efficacy across the alpha cycle, indicating that instantaneous firing rate alone is insufficient to account for the phase-dependent modulation of efficacy.

Together, these analyses show that during periods of strong alpha, firing is rhythmically suppressed while transmission probability per presynaptic spike is higher overall. Within the alpha cycle, efficacy varies with phase and peaks after the firing-rate maximum.

## Discussion

Spike transmission is generally expected to increase with neuronal excitability because a synaptic input is more likely to elicit a spike when the membrane potential is closer to threshold (Carandini and Ferster 2000). Previous work relating spike transmission to oscillatory power and phase is consistent with this expectation (Fujisawa et al. 2008; Jia et al. 2013; He et al. 2021). Our findings diverge from this picture in two ways. First, periods of strong alpha activity were associated with higher efficacy despite reduced overall firing. Second, within the alpha cycle, efficacy peaked approximately 14 ms after the firing rate maximum, such that similar levels of activity were associated with different efficacies on the rising and falling phases of the cycle. This delay suggests that the probability of spike transmission is not determined solely by the instantaneous presynaptic or postsynaptic firing rate but also depends on the recent history and temporal structure of activity across the alpha cycle.

One possibility is that during periods of high alpha and low firing, rhythmic suppression concentrates the remaining spikes into restricted phases of the oscillatory cycle. This temporal compression could increase the coincidence of convergent presynaptic inputs, producing nonlinear cooperativity and thereby increasing their postsynaptic impact (Alonso et al. 1996; English et al. 2017; Jia et al. 2013). However, because coincidence is greatest at the firing-rate maximum, cooperativity alone cannot explain the delayed peak in efficacy. A delayed enhancement could instead arise from the recent history of presynaptic activity. At facilitating synapses, preceding spikes transiently increase the efficacy of subsequent spikes, allowing synaptic strength to reflect not only instantaneous firing but also activity accumulated over the preceding tens of milliseconds (Markram et al. 1998; Zucker and Regehr 2002; English et al. 2017). Thus, spikes concentrated near the firing rate maximum could transiently facilitate subsequent transmission, causing efficacy to remain elevated as population firing begins to decline and thereby contributing to the phase lag and hysteresis observed here.

On the functional level, one possibility is that alpha implements a low-activity, high-gain operating regime during periods of reduced task engagement, attention, or sensory demand. Rhythmic inhibition would suppress firing for much of each cycle, reducing overall spike output, while the accompanying increase in efficacy could partly offset the effect of fewer spikes on downstream transmission. Because spikes and the synaptic activity they evoke account for most of the cortical energy budget (Howarth et al. 2012; Attwell and Laughlin 2001; Lennie 2003), this regime could lower the metabolic cost of communication. In this view, alpha trades continuous high-rate sampling for temporally sparse but more effective communication, allowing cortical circuits to remain responsive despite reduced excitability, and at reduced metabolic cost. Consistent with this idea, stronger alpha in humans has been linked to lower cortical metabolic activity and weaker BOLD signals (Annen et al. 2023; Laufs et al. 2003).

Across species, stronger alpha is associated with lower neuronal activity, including in humans, macaques and ferrets (Chapeton et al. 2019; Haegens et al. 2011; Sellers et al. 2015). Similar to cortical alpha in primates, intracellular membrane potential fluctuations in the mouse barrel cortex during quiescence disappear with sensory stimulation (Crochet and Petersen 2006) and alpha power in rat somatosensory cortex drops markedly after sensory stimulation (Fransen et al. 2016). Indeed, it has been suggested that the 3–5 Hz “alpha-like” oscillation in the mouse visual system shares key behavioral and physiological features with the primate alpha rhythm, including reduced neuronal firing (Einstein et al. 2017), and could therefore be its evolutionary precursor (Nestvogel and McCormick 2022; Senzai et al. 2019). Thus, our findings may reflect a general, evolutionarily conserved mechanism by which cortical circuits maintain efficient communication during states of reduced sensory engagement.

Important next steps will be to determine how efficacy modulation varies across cortical layers and cell types, and whether the same phenomenon is present in other cortical areas and species, including humans. Direct measurements of identified synapses will be needed to establish the cellular mechanisms underlying the delayed increase in efficacy. More broadly, our results suggest that alpha oscillations may allow cortical circuits to reduce overall spike output while preserving effective communication by concentrating activity into high-gain phases of the oscillatory cycle. This could provide a general mechanism for maintaining sensitivity to relevant inputs while reducing the energetic cost of sustained high-rate activity.

## Methods

### Animals and surgical procedures

Two adult common marmosets (*Callithrix jacchus*) (Monkey O: male, 4 years old, Monkey A: female, 5 years old) were used for this study. All surgical procedures were performed with the animal under general anesthesia in an aseptic environment in accordance with the recommendations in the *Guide for the Care and Use of Laboratory Animals of the National Institutes of Health*. All experimental methods were approved by the Institutional Animal Care and Use Committee (IACUC) of the Salk Institute for Biological Studies and conformed with NIH guidelines. Each animal was implanted with a custom 3D-printed titanium headpost during a first surgery. The headpost was fixed to the skull without bone screws using All-Bond Universal dental adhesive (BISCO) and Metabond dental cement, as described previously (Jendritza et al. 2023). After recovery and behavioral training, a second surgery was performed in which an 8-mm-inner-diameter titanium recording chamber was implanted over the left posterior parietal cortex. Chamber placement was centered on area VIP and provided access to adjacent parietal areas including VIP, MIP, PEC, LIP and AIP. Implant placement was planned from individual CT scans using a template marmoset brain (Liu et al. 2021) registered to each animal’s skull anatomy. Anesthesia was induced with a mixture of Alfaxalone and Midazolam and Meloxicam was given prior to the surgery. Animals were intubated and breathed spontaneously throughout the procedure. Anesthesia was maintained with Isoflurane. Perioperative analgesia consisted of sustained-release Buprenorphine. Physiological parameters, including respiration rate, heart rate and body temperature, were continuously monitored throughout surgery.

### Behavioral tasks

The following sequence of tasks was performed during recording sessions. **Eye calibration task:** Animals fixated five or nine visual targets distributed across the monitor, typically for 3–5 repetitions per location. These data were used to calibrate eye position for the remainder of the session. **Target detection task:** After a variable delay from the preceding trial (median, 0.76 s; range, 0.69–2.26 s), a small circular target appeared on a uniform gray background, 2.5° to the left or right of a fixed central location. The target consisted of a black central disk (∼0.13° diameter) surrounded by a white halo with opacity decreasing linearly to zero at an outer diameter of ∼0.66°. Beginning at target onset, high-contrast black bars (2° width; horizontal or vertical orientation) spanning the full monitor were flashed for 125 ms followed by a 25-ms blank interval. To obtain a reward, animals were required to maintain fixation on the target for 600–900 ms. **CSD flash free-viewing task:** The animal freely viewed a uniform gray screen while brief full-screen black flashes (125 ms duration, 0.5–1 s inter-flash interval) were presented. **Spontaneous free viewing:** At the end of each session, we recorded 10 min of spontaneous activity without any task. The monitor displayed a uniform gray screen, and the animal was allowed to look around freely or close its eyes. Each session typically yielded ∼2.5 h of electrophysiological data. We recorded 46 sessions in total (28 in Monkey A and 18 in Monkey O), comprising 58 probe penetrations (32 in Monkey A and 26 in Monkey O). The target detection task was not performed in five of the sessions in Monkey A.

### Experimental setup and electrophysiological recordings

Electrophysiological recordings were performed during head fixation with the animals seated in a custom marmoset chair, 38 cm in front of an LCD monitor (ASUS VG248QE, 120 Hz refresh rate). Eye position was monitored with a video-based infrared eye tracker (ISCAN ETL-200, 240 Hz sampling rate). Neural activity was recorded using one or two Neuropixels 1.0 NHP short probes (10-mm shank length; 384 recording channels) (Jun et al. 2017; Trautmann et al. 2025) inserted through a protective silicone membrane and the intact dura. Probes were held by a custom 3D printed probe holder while mounted on a computer-controlled micromanipulator (MPM, New Scale Technologies) and typically inserted at 200µm/min with a final retraction of 300µm at 100 µm/min. Recordings commenced after a 10–30-min stabilization period following probe placement. Signals were acquired using SpikeGLX and the Neuropixels PXIe acquisition system, with the action-potential and local-field-potential bands sampled at 30 kHz and 2.5 kHz, respectively. Signals were referenced online to the probe-tip reference electrode and subsequently re-referenced offline as described below. Across both animals, we recorded 46 sessions (28 in Monkey A, 18 in Monkey O), comprising 58 Neuropixels penetrations (32 and 26, respectively) and 10,122 neurons. Sessions typically yielded approximately 2.5 h of electrophysiological data.

### Neural data preprocessing and spike sorting

Initial preprocessing was performed using CatGT to remove recording artifacts and gaps, and Tprime was employed to synchronize timestamps across multiple probes and digital event markers from the NIDAQ system. Spike sorting was performed using Kilosort 4. Clusters were included as single unit activity only if they had: (1) a total session spike count > 1000, (2) < 2% refractory period violations (2 ms window), and (3) were located within cortical boundaries, as determined manually from the noise floor of the data. Potential double-counted units were removed if they exhibited waveform similarity r≥0.8 and synchronous firing > 5% within a 0.5 ms window.

### LFP and alpha-band analysis

Local field potential (LFP) signals were downsampled to 1 kHz and channel-wise median subtraction was applied to remove DC offsets. Power Spectral Density (PSD) was computed via Fast Fourier Transform (FFT) on 2-second segments of spontaneous activity recorded during the final 10 minutes of each session. The PSD was first calculated for each individual electrode and then averaged across channels to provide a single spectrum per probe. For each penetration, we identified the highest local maximum of the measured spectrum between 5 and 40 Hz. We fitted a straight line to log₁₀ power versus log₁₀ frequency from 3 to 40 Hz, excluding 6–16 Hz, and expressed power at the measured peak relative to the fitted background in dB. For alpha band specific analysis and correlation with reaction times, the mean LFP across channels was calculated and the resulting signal was bandpass filtered using a 4th-order Butterworth filter with a center frequency of 11 Hz and a bandwidth of ±4 Hz. Instantaneous phase and envelope were extracted via the Hilbert transform. Slow changes in alpha amplitude over the course of a recording were removed by linear detrending. High- and low-alpha periods were defined separately for each probe penetration as contiguous periods in which the envelope exceeded the 70th percentile or fell below the 30th percentile, respectively.

We computed spike-time autocorrelograms for individual units from the final 10 minutes of spontaneous gray-screen viewing. Each autocorrelogram was rescaled to span 0–1 before averaging across units. To construct the peak-lag histogram, we fit a tenth-order polynomial to each unit’s autocorrelogram and selected the lag of its highest local maximum, using the overall fitted maximum when no local maximum was found. The selected lags were grouped in 1.5-ms bins. To assess the stability of the two pooled peak locations, we generated 2,000 bootstrap samples by resampling recording days within each animal and units within each sampled day. In each sample, we recomputed the mean autocorrelogram and the histogram, smoothed both curves with a moving average spanning approximately 7 ms, and identified the most prominent local peak between 65 and 115 ms. We report the 2.5th and 97.5th percentiles of the resulting peak lags. For spectral analysis of the mean autocorrelogram, we used lags up to 500 ms and subtracted the mean over the final 100 ms to set the baseline to zero. The curve was then mirrored and tapered before an FFT was used to locate the peak within 5–20 Hz, with a 95% confidence interval from 2,000 bootstrap draws, as described above.

Spike-LFP phase locking was quantified using the pairwise phase consistency metric (Vinck et al. 2010). Pairwise phase consistency spectra were calculated for units with at least 10 spikes during the 10 minutes period of spontaneous gray-screen viewing. Statistical significance of phase locking was assessed using 200 surrogate datasets generated by circularly shifting the LFP within each 2-s epoch while leaving spike times unchanged. At each frequency, an empirical one-sided p-value was calculated as the fraction of surrogate pairwise phase consistency values greater than or equal to the observed value. P-values were FDR-corrected across frequencies (q < 0.05), and neurons were classified as significantly phase-locked if at least two adjacent bins between 0 and 40 Hz were significant. To quantify alpha-band phase locking, we calculated the percentage of all eligible units with at least two adjacent bins within 7–15 Hz that were significant after FDR correction and had PPC above the mean shuffled PPC. For the mean and median spectra shown in Fig. 1g, peak frequency was estimated as the vertex of a parabola fitted to the strongest local maximum within 7–15 Hz and the two frequency bins on either side. We resampled recording days within each animal and units within each sampled day. In each of 2,000 bootstrap draws, we recomputed both spectra and refit their peaks. The 95% confidence intervals were given by the 2.5th and 97.5th percentiles of the fitted peak frequencies.

### Identification of putative monosynaptic connections and estimation of efficacy

Putative monosynaptic interactions were identified between all pairs of simultaneously recorded single units using normalized spike-time cross-correlograms (CCGs; 0.5-ms bins, ±100 ms lag). To remove slow co-fluctuations in firing rate and specifically select for sharp peaks, we computed two corrected CCGs independently: (1) calculated by subtracting a 10-ms running-median predictor and (2) calculated by subtracting the CCG after convolution with a triangular kernel spanning 21 non-zero 0.5-ms bins (−5 to +5 ms), which is mathematically equivalent to independent local jittering of spike times by up to ±2.5 ms (Stark and Abeles 2009). These conservative short windows were chosen to avoid false positive detection of non-sharp peaks arising from correlated firing. Neuron pairs were classified as putatively monosynaptically connected if the same lag bin between 0 ms and 15 ms exceeded seven standard deviations of the baseline noise in both corrected CCGs, with baseline noise estimated separately for each correction from the ± 50 ms to ± 100 ms region of the corrected CCG (Trepka et al. 2022). Among bins that passed both thresholds, we selected the bin with the highest convolution-corrected value and retained only pairs whose selected peak occurred at a lag of at least 1 ms, to reduce the inclusion of near-zero-lag peaks that could arise from shared input. Connections with a low baseline coincidence probability <10⁻⁴ were also excluded. CCGs for each alpha condition were independently recomputed for significant connections at 1 ms bin size and efficacy was quantified as the mean of the median-corrected cross-correlogram values within ±1 ms around the monosynaptic peak identified previously from the full session data. For estimation of the axonal propagation velocity (Fig. 3g), we grouped neuron pairs into 10 percentile bins by estimated inter-neuron distance and fit a line to the mean distance and mean CCG peak delay in each bin. The grey band shows pointwise 95% confidence intervals for the fitted mean delay. To quantify uncertainty in the slope, we resampled penetrations with replacement 10,000 times, retained all pairs from each sampled penetration, and recomputed the bins and fit in each draw. We used the 2.5th and 97.5th percentiles of the bootstrap slopes as confidence limits and inverted them to obtain the velocity interval. We assessed whether the slope differed from zero using the same two-sided bootstrap procedure as for the phase offset. Inter-neuron distance was estimated as the Euclidean distance between units in the plane of the probe, using the median x and y coordinates of the spikes assigned to each unit by Kilosort.

### Correlation of alpha amplitude and reaction time

Due to the behavioral task design, animals were allowed to make eye movements throughout the task. The stimulus could therefore fall in either the left or right visual field, depending on the animal’s gaze at stimulus onset. Given that alpha has been shown to have hemisphere-specific suppressive effects, and that our recordings were performed in the left hemisphere, we restricted the analysis to trials in which the stimulus appeared in the right visual field, determined from prestimulus eye position. Five sessions were excluded from the reaction-time analysis because they contained substantial artifacts in the eye-tracking data. Sessions were required to contain at least 120 trials with reaction times below 1.5 s, and the main analysis was restricted to reaction times ≤3 s. Robustness to this cutoff was assessed by repeating the analysis with maximum reaction times ranging from 0.5 to 4 s (Supplementary Fig. 1). We paired the animal’s reaction time on each trial with the alpha amplitude from each available probe. At the 3-s cutoff, this yielded 2,008 probe–trial observations from 12 sessions in Monkey A and 6,694 from 17 sessions in Monkey O. For each animal, we calculated the Pearson correlation across 20 RT percentile bins using each bin’s RT midpoint and mean alpha amplitude from −450 to −250 ms relative to target onset (Fig. 2d). For Fig. 2e, we repeated the correlation in consecutive 10-ms windows and applied FDR correction across windows within each animal.

### Statistical comparison of high- and low-alpha conditions

Differences in efficacy between high- and low-alpha periods were assessed using a penetration-clustered signed-rank permutation test (Rosner et al. 2006). Analyses were restricted to excitatory connections with at least 10 presynaptic spikes in each condition. For each connection, the paired efficacy difference was calculated as high-alpha efficacy minus low-alpha efficacy, and a Wilcoxon signed-rank statistic was computed across connections. To account for within-penetration dependence, signed-rank contributions were aggregated within each probe penetration, and statistical significance was assessed by penetration-level sign randomization. For each of 10,000 permutations, the signs of all signed-rank contributions within a probe penetration were jointly flipped with probability 0.5, independently across penetrations. Two-sided permutation p-values were calculated as the proportion of permuted absolute test statistics greater than or equal to the absolute observed statistic, with a +1 correction applied to the numerator and denominator to avoid zero-valued p-values when no sampled permutation was as extreme as the observed effect (Phipson and Smyth 2010). When no permuted statistic was at least as extreme as the observed statistic, the corrected p-value was 1/10,001, which we report as p ≤ 0.0001. The 2.5th and 97.5th percentiles of the permutation distribution were used to characterize the corresponding null distribution. For visualization of the condition medians, 95% bootstrap confidence intervals were obtained from 10,000 bootstrap resamples of the neuronal pairs separately for the high- and low-alpha conditions. For the spike-count-matched control, we repeatedly shortened randomly selected intervals in the condition with more presynaptic spikes until the counts matched for that connection. For the spontaneous-activity control, efficacy was recomputed during the final 10 minutes of spontaneous activity for pairs identified from full-session data. Firing-rate differences were tested analogously using a penetration-clustered sign-flip permutation test on the mean paired high- versus low-alpha firing-rate difference across units, with 10,000 penetration-level permutations and the same two-sided p-value correction.

### Phase-resolved analysis of efficacy and firing rate

Phase-resolved analyses were performed during periods of high alpha amplitude (≥70th percentile), with the alpha cycle divided into 12 phase bins. Analyses of efficacy were restricted to excitatory connections with valid efficacy estimates in all bins and at least 10 presynaptic spikes per bin. For each connection and phase bin, we calculated efficacy as the mean of the median-corrected cross-correlogram values within ±1 ms of the peak latency identified from the full-session data. Population efficacy was quantified as the median across connections and firing rate as the mean across units. The population firing-rate curve (Fig. 4c) included all sorted clusters within the cortical channel bounds, including well-isolated single units. For Fig. 4f, we averaged firing rates separately for the presynaptic and postsynaptic single units in the analyzed connections. Phase modulation was quantified using a first-harmonic cosinor model, *y*(*θ*) = *β*_0_ + *β_c_* cos(*θ*) + *β_s_* sin(*θ*) with modulation amplitude 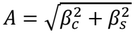 and peak phase *ϕ* = *atan*2(*β_s_*, *β_c_*). Significance was assessed using 10,000 penetration-clustered permutations, applying a common circular phase shift to all observations from a penetration. Circular-linear correlations were tested using penetration-clustered phase-label permutations. Permutation p-values were calculated with the +1 correction. For visualization, 95% confidence intervals were obtained from 10,000 penetration-clustered bootstrap resamples. The phase offset between efficacy and population firing rate was calculated as Δ*_ϕ_* = *wrap*(*ϕ_eff_* − *ϕ_FR_*). Its 95% confidence interval was obtained from 10,000 penetration-clustered bootstrap resamples. The two-sided bootstrap p-value was calculated as twice the smaller fraction of estimates above or below zero, counting exact zeros as half in each tail. When the smaller tail count was zero, we reported *p* < 2/*B*, where B is the number of valid bootstrap draws. Phase differences were converted to temporal delays as Δ*T* = Δ*_ϕ_*/(2*πf*), with *f* = 11 *Hz*.

### Firing-rate-normalized efficacy

To test whether efficacy modulation could be explained by an instantaneous proportional dependence on postsynaptic firing rate, rate-normalized efficacy (“gain”) was calculated for each connection as *G*(*θ*) = *E*(*θ*)/*FR_post_*(*θ*). Connections with non-positive postsynaptic firing rates in any phase bin were excluded to avoid division by zero. This rate-normalized efficacy was summarized as the median across connections and analyzed using the same bootstrap and permutation procedures described above.

## Data availability

The data supporting the findings of this study are available from the corresponding author upon reasonable request.

## Code availability

The code used to reproduce the figures will be made publicly available on GitHub upon publication.

## Acknowledgements

We thank Catherine Williams for help with the animals, Nick Dotson for support with the experiments and scientific discussions, and Blake Mitchell and Jiakun Fu for helpful discussions.

## Author contributions

Conceptualization, P.J. Methodology, P.J. Investigation, P.J. Formal analysis, P.J. Visualization, P.J. Funding acquisition, P.J. and J.H.R. Supervision, J.H.R. Writing – original draft, P.J. Writing – review and editing, P.J. and J.H.R.

## Supplementary Figures

**Supplementary Figure 1.**
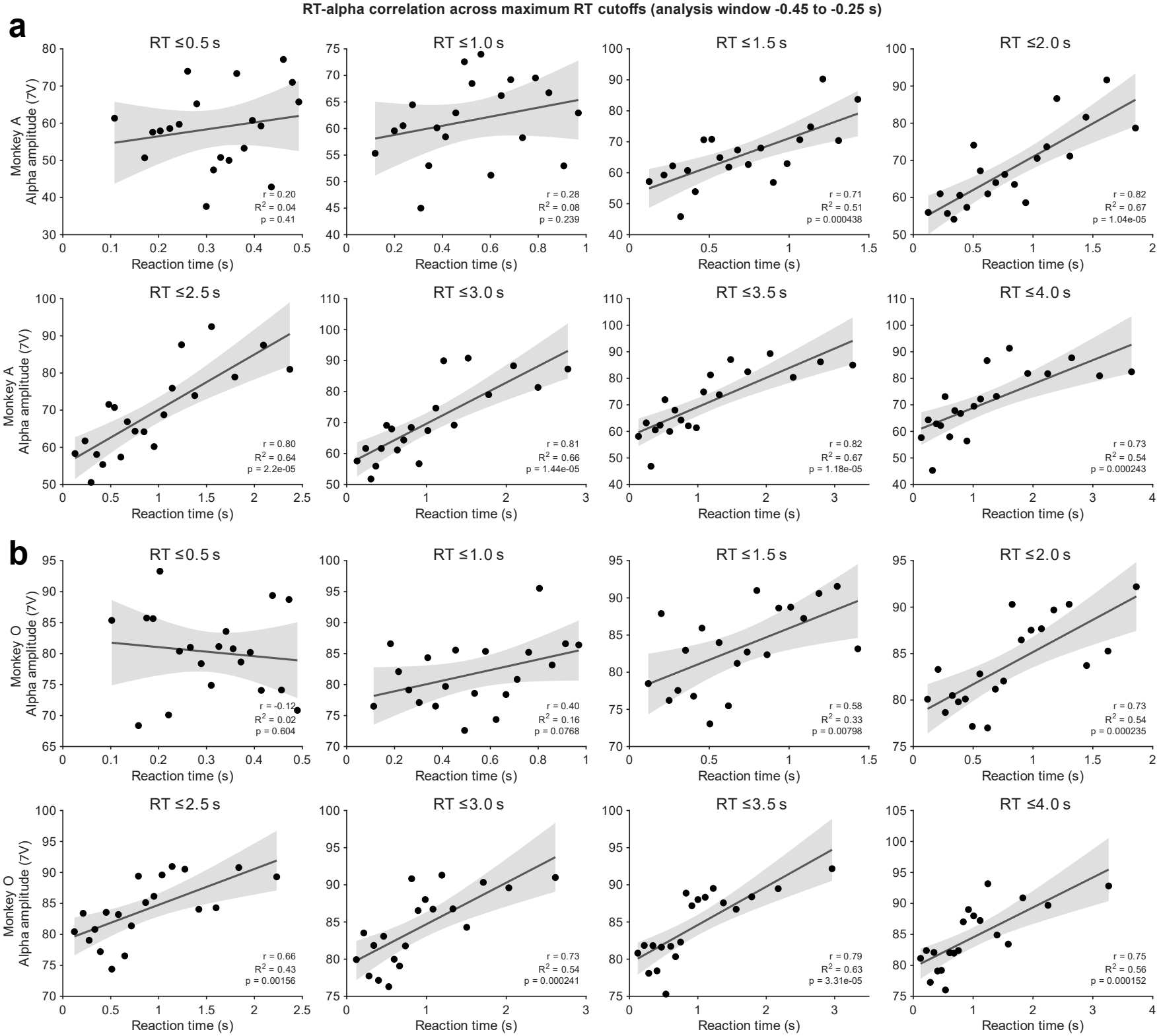
| Relationship between prestimulus alpha amplitude and reaction time across RT cutoffs. **a)** Monkey A. **b)**, Monkey O. For each animal, probe–trial observations were pooled across sessions and the analysis was repeated using different maximum reaction-time (RT) cutoffs, from RT ≤ 0.5 s to RT ≤ 4.0 s. Within each cutoff condition, the retained observations were binned into 20 RT percentile bins, and alpha amplitude was averaged in a prestimulus window from −0.45 to −0.25 s relative to target onset. Each point represents one RT bin, plotted as mean prestimulus alpha amplitude versus the midpoint of that bin’s RT boundaries. Gray lines indicate linear regression fits, and shaded regions denote 95% confidence intervals. The corresponding Pearson correlation coefficient (r), coefficient of determination (R^2^), and p-value are shown in each panel. Across a broad range of RT cutoffs (1.0–4.0 s), the correlation between prestimulus alpha amplitude and reaction time remained positive in both animals and was significant in both at cutoffs of 1.5–4.0 s, indicating that the observed relationship was robust to the choice of maximum RT threshold.

**Supplementary Figure 2.**
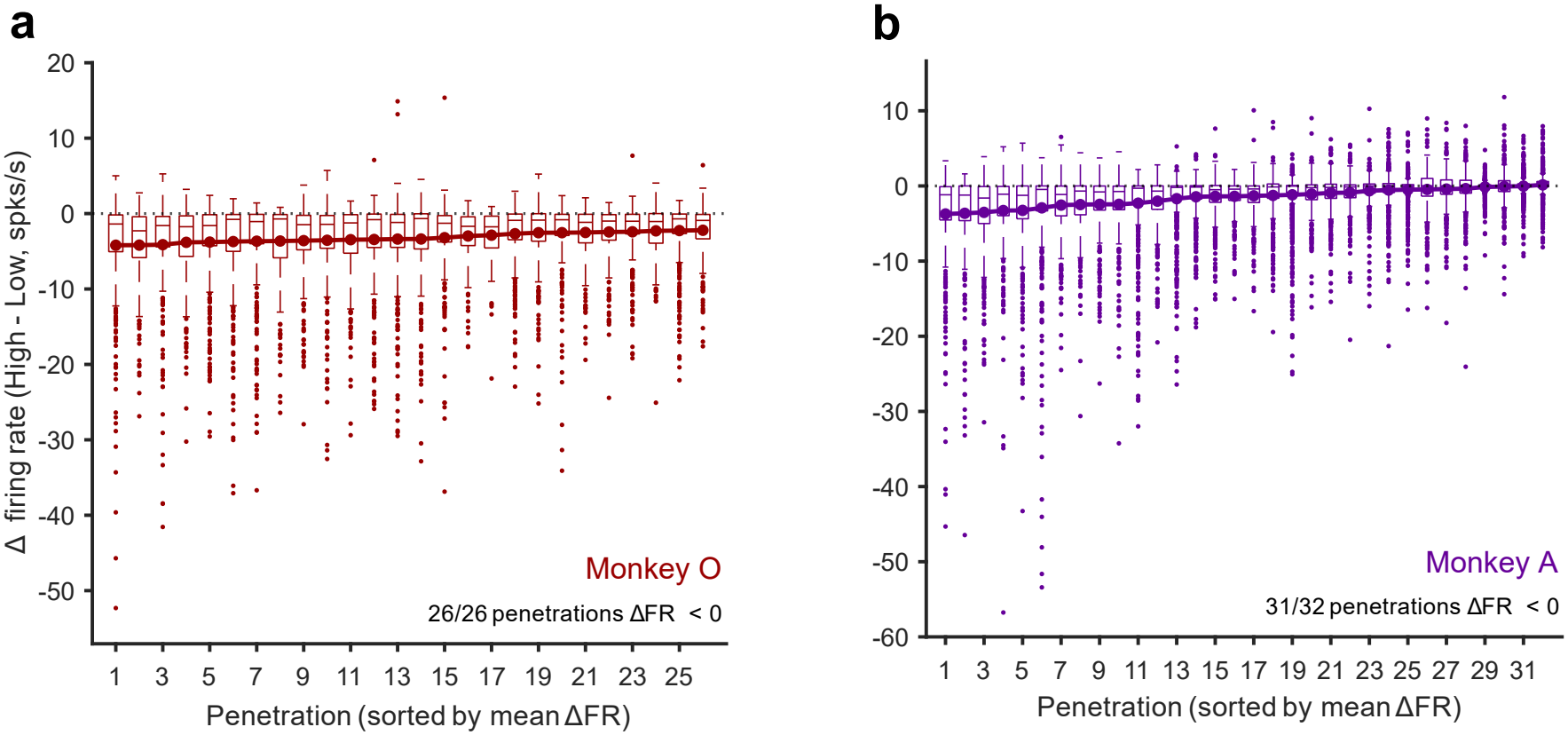
| Reduction in firing rate during high-alpha periods across individual recording penetrations. Distributions of firing-rate differences between high- and low-alpha periods (Δ firing rate = high alpha − low alpha) are shown for Monkey O **(a)** and Monkey A **(b)**. Each boxplot shows the distribution of Δ firing rates across simultaneously recorded units for one recording penetration. Penetrations are ordered by their mean Δ firing rate. Negative values indicate lower neuronal firing rates during high- compared with low-alpha periods. 26 out of 26 penetrations and 31 out of 32 showed a negative firing rate difference in Monkey O and A, respectively.

**Supplementary Figure 3.**
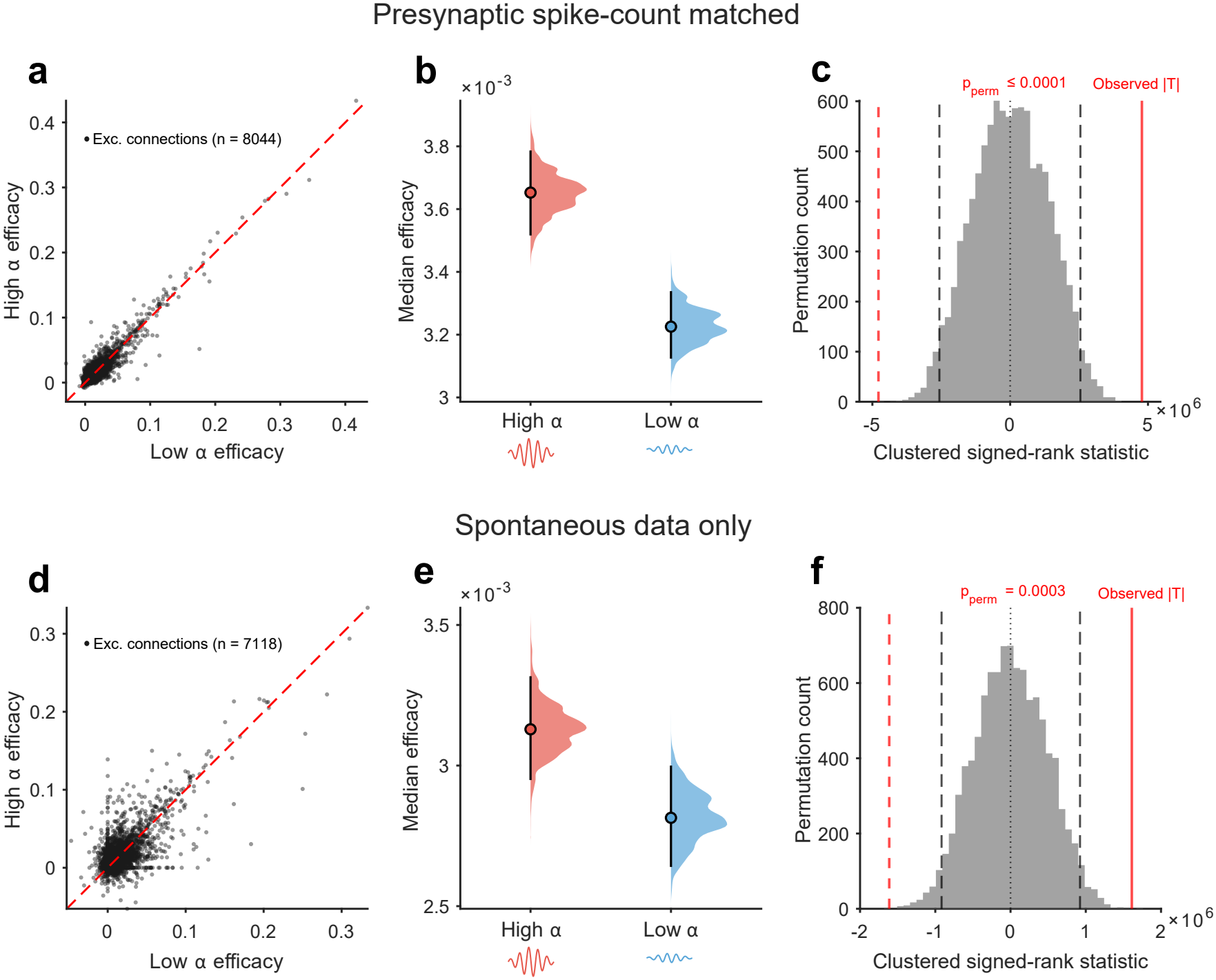
| Control analyses for the increase in efficacy during high-alpha periods. **a–c**, Presynaptic spike-count matched analysis. The number of presynaptic spikes contributing to the CCG was matched between high- and low-alpha conditions for each connection. **a)** Efficacy during low- versus high-alpha periods for all putatively excitatory connections included in the analysis (n = 8,044). Each point represents one connection; the dashed red line indicates unity. **b)** Population median efficacy during high- and low-alpha periods. Points indicate the observed medians and vertical lines indicate 95% bootstrap confidence intervals; shaded distributions show bootstrap estimates. **c)** Clustered signed-rank permutation distribution for the paired efficacy difference between high- and low-alpha conditions. Red lines indicate the observed statistic, and dashed black lines indicate the central 95% of the permutation distribution. **d–f**, Spontaneous-data-only analysis. The analysis was repeated using only the final 10 min of spontaneous gray-screen viewing, excluding task periods and visual stimulation, for connections previously identified from full-session data. **d)** Efficacy during low- versus high-alpha periods for putatively excitatory connections included in the spontaneous-data analysis (n = 7,118). **e)** Population median efficacy during high- and low-alpha periods with 95% bootstrap confidence intervals. **f)** Clustered signed-rank permutation distribution for the paired efficacy difference between high- and low-alpha conditions. Both control analyses showed higher efficacy during high-alpha periods.

